# Expression variation analysis of STAT3 signalling pathway in blood plasma of triple-negative breast cancer patients

**DOI:** 10.64898/2026.12.28.777066

**Authors:** Justas Burauskas, Aistė Gerulaitytė, Ieva Vaicekauskaitė, Monika Drobnienė, Agnė Šeštokaitė, Rasa Sabaliauskaitė

## Abstract

**Background:** Triple-negative breast cancer (TNBC) is the most aggressive subtype of breast cancer with the lowest 5-year survival rate. Standard treatment often involves chemotherapy, however, up to 50% TNBC patients develop resistance. Examination of liquid biopsy samples collected during cancer treatment can help to non-invasively understand and monitor the effectiveness of treatment.

**Methods:** In total 94 patients with confirmed stage II–III disease were admitted and treated in the National Cancer Institute between 2019 and 2022. Six potential gene expression biomarkers were analysed using reverse transcription quantitative PCR (RT-qPCR) in paired blood plasma samples collected before and after neoadjuvant chemotherapy.

**Results:** Expression of *R-RAS-2*, *BCL-2*, *NFIB* and *STAT3* was significantly lower after neoadjuvant chemotherapy (Benjamini–Hochberg-adjusted P, BH P ≤ 0.002), with *R-RAS-2* decreasing 2,06 times while *ALDH1A1* and *UPF3A* did not change significantly.

**Conclusions:** Neoadjuvant chemotherapy in TNBC was accompanied by a consistent decrease in circulating *R-RAS-2*, *BCL-2*, *NFIB* and *STAT3* expression, suggesting that plasma gene expression reflects treatment-related changes. However, the predictive value of these genes for treatment outcome was not confirmed, and larger prospective studies with independent validation are needed.

## INTRODUCTION

Breast cancer is one of the most common cancers worldwide, with the most aggressive subtype known as triple-negative breast cancer (TNBC) (Akram et al. 2017; Feng et al. 2018). TNBC accounts for about 10–15% of all cases (Aysola et al. 2013; Hon et al. 2016) and is characterised by the absence of estrogen receptors (ER), progesterone receptors (PR), and HER2, making it more challenging to treat (Kim et al. 2017). TNBC tends to grow and spread more quickly than other breast cancer types, leading to a worse prognosis and shorter overall survival. It is more common in younger women, those of African descent, and those with *BRCA1* mutations (Feng et al. 2018). TNBC treatment has evolved to often include neoadjuvant chemotherapy (NAC), which can shrink tumours and make surgery less extensive. This approach also allows assessment of the tumour’s response to treatment, providing prognostic information (Asaoka et al. 2020). Despite the initial responsiveness, up to 50% TNBC patients develop resistance to chemotherapy (Kim et al. 2018), leading to recurrence and metastasis. Chemoresistance in TNBC is driven by multiple mechanisms, including genetic mutations, drug efflux pumps, enhanced DNA repair, and changes in the tumour microenvironment. Monitoring changes in gene expression is especially convenient in plasma samples, which are minimally invasive and allow repeated sampling. Repeated plasma sampling allows monitoring of the tumour’s genetic landscape over time, facilitating early detection of recurrence, and adjusting treatments promptly based on the tumour’s evolution (Zhang and Yeung 2023).

Overexpression of the *STAT3* (Signal Transducer and Activator of Transcription 3) signalling pathway is known to increase resistance to chemotherapy (Liu et al. 2024; Nedeljković and Damjanović 2019; Subhan 2024). Elevated *STAT3* levels have been associated with increased cancer cell survival and proliferation. This pathway supports the maintenance of cancer stem cells, which are often more resistant to chemotherapy and play an important role in tumour recurrence. In addition, *STAT3* influences the tumour microenvironment by modulating the behaviour of surrounding non-cancerous cells, such as immune cells and fibroblasts, which can further enhance the tumour’s resistance to treatment (Ma, Qin, and Li 2020; Qin et al. 2019). *STAT3* contributes to chemoresistance in TNBC through interactions with several key genes (*UPF3A*, *BCL-2*, *ALDH1A1*, *NFIB*, and *R-RAS-2*), which were chosen for study due to their roles in the mentioned signalling pathway (Qin et al. 2019). *STAT3* upregulates *ALDH1A1*, contributing to chemoresistance (Kim et al. 2017). *ALDH1A1* is known for its role in maintaining cancer stem cells, which are resistant to chemotherapy. By promoting *ALDH1A1*, *STAT3* helps circulating cancer cells to survive, leading to treatment failure. Studies have shown that inhibiting *STAT3* can reduce *ALDH1A1* levels, making cancer cells more susceptible to chemotherapy (Wei et al. 2022). Next, *STAT3* induces anti-apoptotic pathways by upregulating genes like *BCL-2* allowing cancer cells to evade chemotherapy-induced cell death (Inao et al. 2018; Maji et al. 2018). The *UPF3A* gene, part of the nonsense-mediated decay pathway, may influence the stability of mRNAs encoding resistance-related proteins (Nogueira et al. 2021; Sirkisoon et al. 2018). *R-RAS-2* is involved in activating pathways that contribute to cancer cell survival and drug resistance (Rokavec et al. 2008; Wang et al. 2022). Additionally, while the exact mechanisms remain unknown, the *STAT3* pathway can potentially interact with the *NFIB* gene, which is an important factor in regulating cell proliferation by inhibiting p21 transcription, thus dysregulation of the gene can promote aggressive cancer behaviours.

Monitoring these gene expression changes through accessible biological samples, such as blood plasma could facilitate real-time tracking. The aim of this study was to determine whether the plasma expression of these six genes changes during neoadjuvant chemotherapy in patients with TNBC and whether baseline expression or its change is associated with treatment response, residual disease or disease progression.

## METHODS

### Study setting and participants

In total, blood plasma samples were collected from 94 patients with confirmed stage II–III disease who were admitted to and treated at the National Cancer Institute between 2019 and 2022. The study was approved by the Lithuanian Bioethics Committee (permission No. 2019/02-1084-589), and written informed consent was obtained from all enrolled patients. All patients received neoadjuvant chemotherapy: 12 weekly cycles of carboplatin (AUC 1.5–2) and paclitaxel (80 mg/m²), followed by 3-weekly cycles (repeated four times) of AC (doxorubicin 60 mg/m² plus cyclophosphamide 600 mg/m²). After treatment, enrolled patients underwent surgery, followed by radiotherapy. After NAC, patients were divided into groups with pathological complete response to chemotherapy (n = 62, pCR) and those without (n = 32, no pCR). The response to NAC was evaluated by a pathologist. pCR was defined as the absence of invasive cancer in the breast and axillary lymph nodes (ypT0/in situ, ypN0). Clinical characteristics of the patients are summarised in Table 1.

**Table 1.** Clinical data of TNBC patients.

| **Clinical and demographic indicators** | **TNBC patients, n (%)** |
|---|---|
| TNBC patients (n): | 94 |
| **Response to treatment:** |  |
| Complete response (pCR) | 62 (66%) |
| No pCR | 32 (34%) |
| **Stage:** |  |
| Stage II | 59 (63%) |
| Stage III | 35 (37%) |
| **Nodal status:** |  |
| Negative | 33 (35%) |
| Positive | 61 (65%) |
| **Grade:** |  |
| Grade 2 | 14 (15%) |
| Grade 3 | 80 (85%) |
| **BRCA status:** |  |
| Wild type | 74 (79%) |
| Mutated | 20 (21%) |
| **Ki67%\*:** |  |
| Ki67% ≥ 60 | 61 (66%) |
| Ki67% < 60 | 31 (34%) |
| **PD-L1\*:** |  |
| Negative | 40 (57%) |
| Positive | 30 (43%) |
| **Residual tumour:** |  |
| Negative | 62 (66%) |
| Positive | 32 (34%) |
| **Disease progression:** |  |
| No | 81 (86%) |
| Yes | 13 (14%) |

\* Percentages are calculated from patients with available data (Ki67, n = 92; PD-L1, n = 70). All 94 enrolled patients were included.

### RNA isolation and cDNA synthesis

Total RNA was purified using the miRNeasy Serum/Plasma Kit (Qiagen, Hilden, Germany) from 200 μL blood plasma samples (EDTA blood tubes) according to the manufacturer’s recommendations, with concentrations ranging from 9.60 to 44.60 ng/μL (median 13.70 ng/μL) assessed by NanoDrop™ 2000 (Thermo Fisher Scientific (TFS), Wilmington, DE, USA). Purified RNA was stored at -80 °C until further steps.

cDNA synthesis was performed according to the manufacturer’s recommendations with the Maxima First Strand cDNA Synthesis Kit for RT-qPCR with dsDNase (TFS, Vilnius, Lithuania). For each sample, a positive (added reverse transcriptase) and a negative control (mixture without reverse transcriptase) were prepared. Synthesized cDNA was stored at -80 °C until further analysis.

### RT-qPCR

The expression of the studied genes (*UPF3A*, *BCL-2*, *R-RAS-2*, *STAT3*, *NFIB* and *ALDH1A1*) and the housekeeping gene (*GAPDH*) was analysed by the RT-qPCR method. The reaction was performed using Maxima SYBR Green qPCR Master Mix (2X) (ROX Solution, TFS, Vilnius, Lithuania), following the manufacturer’s recommendations. qPCR primers from Metabion (Planegg, Germany) were used at the final concentration recommended by the manufacturer. A no-template control was included in each run, with 2 μL of nuclease-free water added instead of cDNA. Each reaction was repeated 3 times. Reactions were run on the QuantStudio™ 5 Real-Time PCR System (Applied Biosystems, Foster City, California, USA). RT-qPCR was performed according to the program: 95 °C (10 min), 95 °C (15 s) / 60 °C (1 min) for 45 cycles. The primers used are detailed in the supplementary material (Supplementary Table 1).

### Statistical analysis

Gene expression of selected genes was evaluated in paired blood plasma samples from TNBC patients collected before and after treatment. Data were normalised using the ΔΔCt method with the housekeeping gene *GAPDH*. RT-qPCR data were analysed using QuantStudio Design & Analysis software v1.4.3 (Applied Biosystems, TFS, Singapore). Statistical analyses were performed in R version 4.5.2 (R Foundation for Statistical Computing, Vienna, Austria) using the packages *logistf* (Firth logistic regression), *pheatmap* and *ggplot2* (figures), and *dplyr*, *tidyr* and *readxl* (data handling). All enrolled patients (n = 94) were included in the analyses; missing values were not imputed.

We compared gene expression before and after NAC in the same patients. The normality of the differences was assessed using the Shapiro-Wilk test, and a paired t-test or the Wilcoxon signed-rank test was used as appropriate. The change in expression was calculated as the log₂ fold change (log₂ expression after NAC minus log₂ expression before NAC) and reported as the median paired difference (Hodges–Lehmann estimate, HL) with a 95% confidence interval.

Pre-NAC gene expression was compared between clinical groups (response to treatment, residual disease, Ki67, and other clinical features). Normality in each group was tested using the Shapiro-Wilk test, and equality of variances was tested using the F-test. The groups were then compared using an unpaired t-test (equal variances), Welch’s t-test (unequal variances), or the Wilcoxon rank-sum test (data not normally distributed).

We also tested associations between gene expression and clinical features using Fisher’s exact test, after dividing each gene into high and low expression at the median; odds ratios with 95% confidence intervals are reported.

Analyses other than the before-and-after NAC comparison were considered exploratory. For example, we assessed the association between the change in expression and residual disease, treatment response, and disease progression using Firth logistic regression (odds ratio per 1 log₂ unit, with a 95% confidence interval).

P values were adjusted for multiple testing using the Benjamini-Hochberg (BH) method when multiple genes or comparisons were tested. A two-sided P value < 0.05 was considered statistically significant. Unadjusted P values are denoted P and BH-adjusted P values are denoted BH P.

## RESULTS

### Change in gene expression during neoadjuvant chemotherapy

Gene expression changes were analysed in paired plasma samples before and after NAC treatment (average over 6 months). The fold-change analysis showed that *R-RAS-2* and *BCL-2* most often decreased after NAC, with negative fold changes in 71% and 70% of patients, respectively, followed by *NFIB* (65%) and *STAT3* (62%), whereas *ALDH1A1* and *UPF3A* showed negative changes in only 49% and 52% of patients, respectively (Supplementary Figure 1). Specifically, when comparing median gene expression before *vs* after NAC, *BCL-2, R-RAS-2, STAT3* and *NFIB* expression were significantly lower after treatment (BH P ≤ 0.002 for all four genes; Figure 1A). The HL estimate of the median paired change was largest for *R-RAS-2*: −1.04 log₂ units (95% CI −1.31 to −0.76), roughly a two-fold decrease. The other genes decreased less: *BCL-2* by −0.67 (95% CI −0.91 to −0.44), *NFIB* by −0.36 (−0.55 to −0.15) and *STAT3* by −0.29 (−0.44 to −0.13) (Figure 1B). *ALDH1A1* and *UPF3A* showed no significant differences after treatment (BH P = 0.361 and BH P = 0.255, respectively).

**Figure 1.**
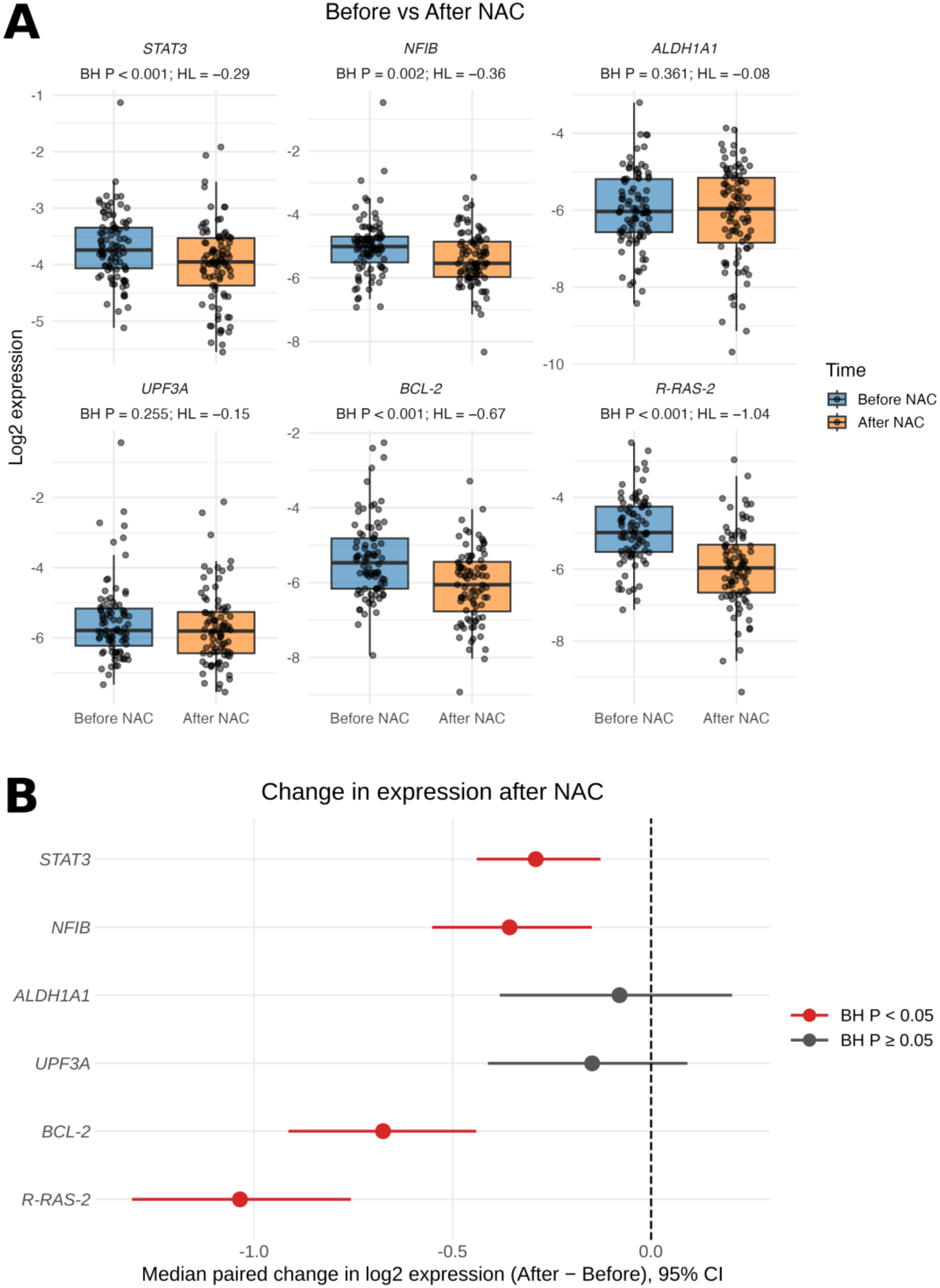
Change in gene expression after NAC. (A) Log₂ normalised expression before and after NAC; boxes show the median and interquartile range, whiskers extend to 1.5 × the interquartile range, points are individual patients. Panel titles show the Benjamini–Hochberg-adjusted P value (BH P) from the paired test selected by the normality of the within-patient differences (paired t-test or Wilcoxon signed-rank test) and the Hodges–Lehmann estimate of the median paired change (HL, log₂ units). (B) Median paired change in log₂ expression (After − Before; HL estimate) with 95% confidence intervals; red indicates Benjamini–Hochberg-adjusted P < 0.05 (BH P).

### Pre-treatment gene expression and clinical features

Postoperative pathological evaluation determined whether residual disease remained, which serves as a marker of chemotherapy effectiveness. When pre-NAC expression was dichotomised at the gene median (high vs low), no gene was significantly associated with residual disease, response to treatment, stage, nodal status, *BRCA* status, grade, PD-L1 status or Ki67 (Fisher’s exact test; Figure 2A). None of the 48 comparisons remained significant after BH correction (smallest unadjusted P = 0.076); unless stated otherwise, P values below are unadjusted.

**Figure 2.**
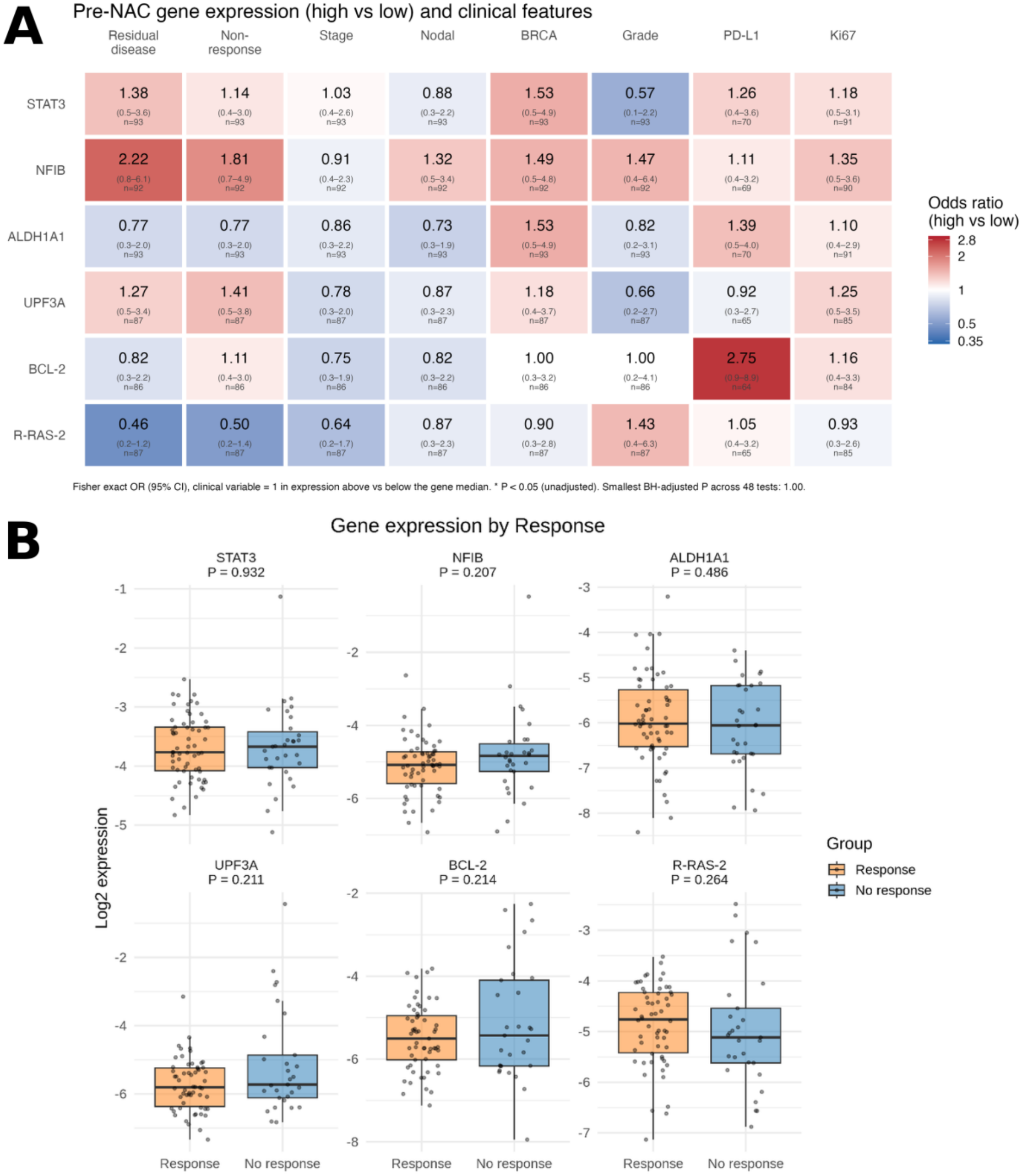
(A) Fisher’s exact test odds ratios (95% CI) for clinical features in patients with pre-NAC expression above *vs* below the gene median; P < 0.05 (unadjusted), no association remained significant after Benjamini-Hochberg correction. (B) Pre-NAC gene expression by treatment response; boxes show the median and interquartile range, points are individual patients, P values are unadjusted.

Regarding residual disease, high pre-NAC *R-RAS-2* expression was not significantly associated with residual disease, although the point estimate suggested lower odds (OR 0.46, 95% CI 0.16–1.23, P = 0.115, n = 87). In a direct comparison, *R-RAS-2* expression also did not differ between patients with and without residual disease (P = 0.691).

Similarly, high *R-RAS-2* expression was likewise not significantly associated with non-response, with a similar direction of effect (OR 0.50, 95% CI 0.18–1.35, P = 0.173, n = 87). Pre-NAC expression of *R-RAS-2*, *BCL-2* and *STAT3* did not differ between response groups (P = 0.264, P = 0.214 and P = 0.932, respectively; Figure 2B).

The strongest association among all 48 comparisons was between high *BCL-2* expression and PD-L1 positivity (OR 2.75, 95% CI 0.89–8.86, P = 0.076, n = 64).

Gene expression also did not differ between Ki67 groups (Ki67 ≥ 60% vs < 60%; all P ≥ 0.146 for pre-NAC expression, P ≥ 0.49 for post-NAC expression and P ≥ 0.27 for the change in expression).

### Change in gene expression and clinical outcome

Finally, we tested whether the change in gene expression during NAC (log₂ fold change) was associated with clinical outcomes using Firth logistic regression (Figure 3). A larger decrease in *STAT3* expression was associated with higher odds of residual disease (OR 0.57 per 1 log₂ unit, 95% CI 0.31–0.99, P = 0.044) and of non-response (OR 0.49, 95% CI 0.26–0.86, P = 0.012). A larger decrease in *UPF3A* was likewise linked to residual disease (OR 0.70, 95% CI 0.48–0.99, P = 0.042), and a larger decrease in *BCL-2* to non-response (OR 0.69, 95% CI 0.46–0.99, P = 0.045). A smaller decrease in *R-RAS-2* was associated with disease progression (OR 2.02, 95% CI 1.16–3.78, P = 0.011; 11 events). None of these associations remained significant after BH correction (adjusted P ≥ 0.11).

**Figure 3.**
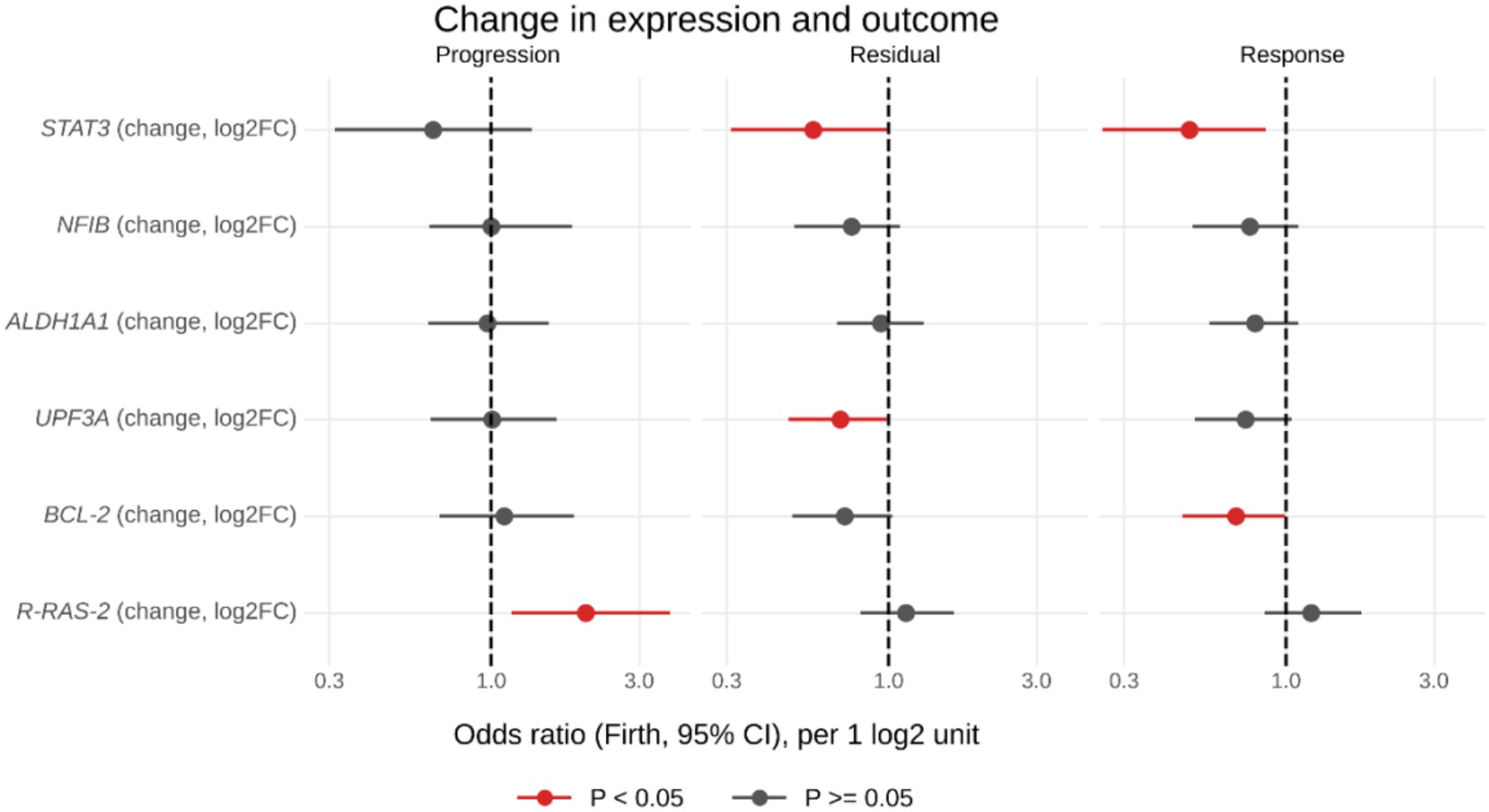
Association of the change in gene expression during NAC (log₂ fold change, After − Before) with disease progression, residual disease and non-response (exploratory analysis). Points are odds ratios per 1 log₂ unit increase in expression change with 95% confidence intervals from Firth penalised logistic regression; the dashed line indicates no association. Red: unadjusted P < 0.05. No association remained significant after Benjamini-Hochberg correction across the six genes (adjusted P ≥ 0.11). The progression analysis is based on 11 events.

## DISCUSSION

In this study of TNBC patients treated with NAC, we observed significant post-treatment downregulation of *BCL-2*, *STAT3*, *NFIB* and *R-RAS-2*, while *ALDH1A1* and *UPF3A* expression remained unchanged. This decrease was observed in paired samples from the same patients and remained significant after multiple-testing correction. In contrast, the associations between baseline expression and treatment outcome were weak. Pre-NAC *R-RAS-2* expression did not differ significantly between response groups or between patients with and without residual disease (P = 0.264 and P = 0.691, respectively), and none of the 48 gene-clinical feature combinations were significant after correction for multiple testing (Figure 2A). Higher *R-RAS-2* expression showed a non-significant association with lower odds of residual disease and of non-response (OR 0.46 and 0.50, respectively), and the relationship between pre-treatment *R-RAS-2* expression and chemotherapy sensitivity should therefore be regarded as hypothesis-generating. To our knowledge, the association between *R-RAS-2* expression and response to NAC has not been directly evaluated in patients with TNBC, so a direct comparison with human data is not possible. Larive et al. demonstrated in genetically modified mouse models that *Rras2* contributes to primary breast tumorigenesis and metastatic progression (Larive et al. 2014). Cifuentes et al. showed that *R-RAS-2* functions as a signalling hub in TNBC, promoting metabolic reprogramming and metastatic traits (Cifuentes et al. 2025). Overexpression of unmutated *R-RAS-2* is sufficient to induce breast cancer in parous female mice, and unmutated *R-RAS-2* is overexpressed in 68% of human breast tumours, most frequently and at the highest levels in TNBC; the highest *R-RAS-2* expression was associated with reduced survival, a higher Ki67 proliferation index, and loss of p53 (Cifuentes et al. 2024). This is in line with our exploratory observation that a smaller decrease in *R-RAS-2* expression during NAC was associated with disease progression (Figure 3), although this association did not remain significant after correction. The direction of the baseline effect (a better response in patients with higher baseline *R-RAS-2* expression) differs from the literature, although the baseline association was not significant and may therefore reflect chance or limited statistical power, and circulating transcripts in plasma measured by RT-qPCR may not mirror tumour expression. Highly proliferative tumours may be more sensitive to DNA-damaging chemotherapy but more aggressive. In TNBC, high Ki67 has been associated with a higher pathological complete response (pCR) rate, but poorer relapse-free and overall survival (Keam et al. 2011), and achieving pCR is associated with improved long-term outcomes (Cortazar et al. 2014). Larger studies are needed to establish whether *R-RAS-2* expression has any predictive value.

The significant decrease in *STAT3* and *BCL-2* expression after treatment in our cohort suggests that NAC suppresses key tumour cell survival pathways in TNBC. Constitutive activation of *STAT3* has been repeatedly documented in breast cancer and is associated with aggressive clinical features and reduced survival (Banerjee and Resat 2016). *STAT3* directly regulates transcription of anti-apoptotic genes, including *BCL-2*. In breast cancer cell models, Real et al. demonstrated that *STAT3*-mediated *BCL-2* overexpression reduced chemotherapy-induced apoptosis, supporting a functional role in drug resistance (Real et al. 2002). Our data differ from published tissue-based studies in one respect. In TNBC treated with neoadjuvant anthracycline-based chemotherapy, absence of *BCL-2* protein expression in pre-treatment tumour tissue independently predicted a higher pathological complete response rate (Abdel-Fatah et al. 2013), whereas in our cohort pre-NAC *BCL-2* and *STAT3* expression in plasma did not differ between response groups (P = 0.214 and P = 0.932, respectively; Figure 2B) and was not significantly associated with residual disease or other clinical features (Figure 2A). In exploratory analyses a larger decrease in *STAT3* and *BCL-2* expression during NAC was associated with residual disease or non-response rather than with a favourable outcome (Figure 3), although none of these associations remained significant after correction for multiple testing. The reasons for these differences are uncertain: plasma transcripts may derive from both tumour and non-tumour cells, and the magnitude of change may depend on baseline levels and tumour burden. No clinical TNBC study has, to our knowledge, examined paired pre- and post-NAC *STAT3* and *BCL-2* expression in blood by RT-qPCR; the post-treatment reduction in our study is consistent with decreased survival signalling during treatment, but its predictive value remains to be demonstrated.

We also observed significant downregulation of *NFIB* following therapy. *NFIB* is involved in breast cancer progression through transcriptional regulation. In an epigenomic study in a mouse model of small cell lung cancer, Denny et al. demonstrated that *Nfib* increases global chromatin accessibility and promotes the expression of genes associated with metastasis (Denny et al. 2016). While, *NFIB* overexpression has been linked to enhanced tumour aggressiveness in experimental breast cancer models (Zilli et al. 2021). Therefore, its decrease after treatment in our study may reflect suppression of transcriptional programmes that support invasion and metastatic potential. However, the cited studies are experimental, direct clinical data evaluating *NFIB* modulation during NAC in TNBC are lacking, and in our cohort *NFIB* expression was not significantly associated with response, residual disease or any other clinical feature (all unadjusted P > 0.05; Figure 2).

In contrast, *ALDH1A1* expression did not significantly change after therapy. *ALDH1A1* has been validated as a marker of breast cancer stem-like cells, and *ALDH1*-positive tumours have been associated with worse clinical outcomes and reduced survival (Ginestier et al. 2007; Kida et al. 2016). Tanei et al. showed that *ALDH1*-positive cell populations increased after sequential paclitaxel and epirubicin treatment in breast cancer patients, supporting the concept that these cells are relatively chemoresistant (Tanei et al. 2009). The stable *ALDH1A1* expression in our cohort is compatible with the persistence of such chemoresistant cells during NAC. Unlike tissue-based studies linking *ALDH1* positivity to resistance, however, we found no association between pre-NAC *ALDH1A1* expression in plasma and response or residual disease (OR 0.77 for both; Figure 2A), which may reflect the different material (plasma RT-qPCR *vs* tissue) and the limited power of our study. Although the cited studies were not restricted exclusively to TNBC, these tumours are known to be enriched for stem cell-like characteristics.

Similarly, *UPF3A* expression remained unchanged. Nonsense-mediated mRNA decay (NMD) is increasingly recognised as relevant in tumour biology, particularly in regulating transcript stability and immune signalling (Popp and Maquat 2013), and has been described as having a bipolar, context-dependent role in cancer (Nogueira et al. 2021). *UPF3A* expression was not associated with response, residual disease or other clinical features in our cohort (Figure 2A), and there are currently no TNBC-specific NAC studies demonstrating changes of *UPF3A* expression during treatment, so the role of this gene in chemotherapy response remains unclear.

We did not detect significant associations between gene expression and Ki67 status, whether expression was measured before NAC, after NAC or as the change during treatment. Ki67 is a marker of tumour cell proliferation, and a meta-analysis of more than 12,000 patients showed that high Ki67 is associated with worse prognosis in early breast cancer (de Azambuja et al. 2007). Our findings contrast with the report by Cifuentes et al., in which higher *R-RAS-2* expression in breast tumours was associated with a higher Ki67 proliferation index (Cifuentes et al. 2024). Possible explanations are that this relationship was established in tumour tissue, whereas we analysed plasma transcripts, and that most patients in our cohort had high Ki67 (≥ 60% in 66%), which reduces the contrast between groups. These findings suggest that changes in *R-RAS-2* and *STAT3* related signalling were not linked to tumour proliferation levels as measured by Ki67 in our study.

The consistent post-treatment decreases in *BCL-2*, *STAT3*, *NFIB* and *R-RAS-2* expression indicate that NAC is accompanied by measurable changes in circulating transcripts, in line with reduced survival and metastasis-related signalling. In contrast, we could not demonstrate that baseline plasma expression of any of the studied genes predicts response, residual disease or progression, and the exploratory associations with the change in expression did not withstand correction for multiple testing. The limitations of this study include its modest sample size and small number of events (13 patients with progression), single-centre design, measurement of only six genes in plasma without tissue or circulating tumour DNA validation, multiple testing, and the lack of an independent validation cohort. Larger prospective cohorts with pre-specified analysis plans are therefore needed to determine whether *R-RAS-2* or other circulating transcripts can serve as predictive markers in TNBC.

## CONCLUSION

The results show that neoadjuvant chemotherapy in TNBC is accompanied by decreased plasma expression of several genes linked to cell survival and tumour progression, particularly *STAT3*, *BCL-2*, *NFIB* and *R-RAS-2*, while *ALDH1A1* and *UPF3A* remained relatively stable. Baseline expression of the studied genes was not significantly associated with treatment response, residual disease or other clinical features in the primary analysis, and the associations observed for *R-RAS-2* and for the change in expression during treatment were exploratory and did not remain significant after correction for multiple testing. Thus, the value of *R-RAS-2* or the other studied genes as predictive biomarkers in TNBC remains unproven. This study also has important limitations, including a relatively small sample size and the need for further biological validation, and larger prospective studies with independent validation are necessary.

## Author contributions

Conceptualization – Rasa Sabaliauskaitė; Data Curation – Justas Burauskas, Aistė Gerulaitytė, Ieva Vaicekauskaitė, Agnė Šeštokaitė, Monika Drobnienė, Rasa Sabaliauskaitė; Formal Analysis – Justas Burauskas, Agnė Šeštokaitė; Funding Acquisition – Rasa Sabaliauskaitė; Investigation – Justas Burauskas, Aistė Gerulaitytė; Methodology – Rasa Sabaliauskaitė, Agnė Šeštokaitė; Project Administration – Rasa Sabaliauskaitė; Resources – Rasa Sabaliauskaitė; Supervision – Rasa Sabaliauskaitė, Agnė Šeštokaitė; Visualization – Justas Burauskas; Writing – Original Draft Preparation – Justas Burauskas; Writing – Review & Editing – all authors.

