## Supplementary Table 1 and Supplementary Figure 1 for "Expression variation analysis of STAT3 signalling pathway in blood plasma of triple-negative breast cancer patients": Supplements.pdf

**Supplementary Table 1.** Primers used for RT-qPCR. Forward and reverse primer sequences (5′–3′), primer lengths, melting temperatures (Tm) and expected amplicon lengths are shown for the reference genes (*HPRT1*, *GAPDH* and *CEP70*) and the six target genes. *GAPDH* was used for normalisation.

| Gene | Forward primer (5′–3′)<br>Reverse primer (5′–3′) | Length (nt) | Tm (°C) | Amplicon length (bp) |
| --- | --- | --- | --- | --- |
| *GAPDH* | GAA GGT CGG AGT CAA CGG ATT T | 22 | 60 | 148 |
| | ATG GGT GGA ATC ATA TTG GAA C | 22 | 56 | |
| *STAT3* | TTCTGGGCACAAACACAAAAG | 21 | 57 | 145 |
| | TCAGTCACAATCAGGGAAGC | 20 | 53 | |
| *NFIB* | GAGAAATCCCAAGCC AACCA | 20 | 58 | 259 |
| | GATGCAGAGCTG AACAATGG | 20 | 57 | |
| *ALDH1A1* | CCGTGGCGTACT ATGGATGC | 20 | 60 | 167 |
| | CGCAATGTTTTGATGCAGCCT | 21 | 60 | |
| *UPF3A* | CGCCGACCTGAGTCTTTATCC | 21 | 60 | 122 |
| | GGCCTTTGCTGTCAAGGAAG | 20 | 59 | |
| *BCL-2* | ATAACGGAGGCTGGGATGC | 19 | 59 | 149 |
| | TCACTTGTGGCCCAGATAGG | 20 | 599 | |
| *R-RAS-2* | ACATGGAGGCATCAGCAAAGA | 21 | 59 | 115 |
| | CGTGTTGGTTCTGGTGAAGG | 20 | 59 | |

nt, nucleotides; bp, base pairs; Tm, melting temperature.

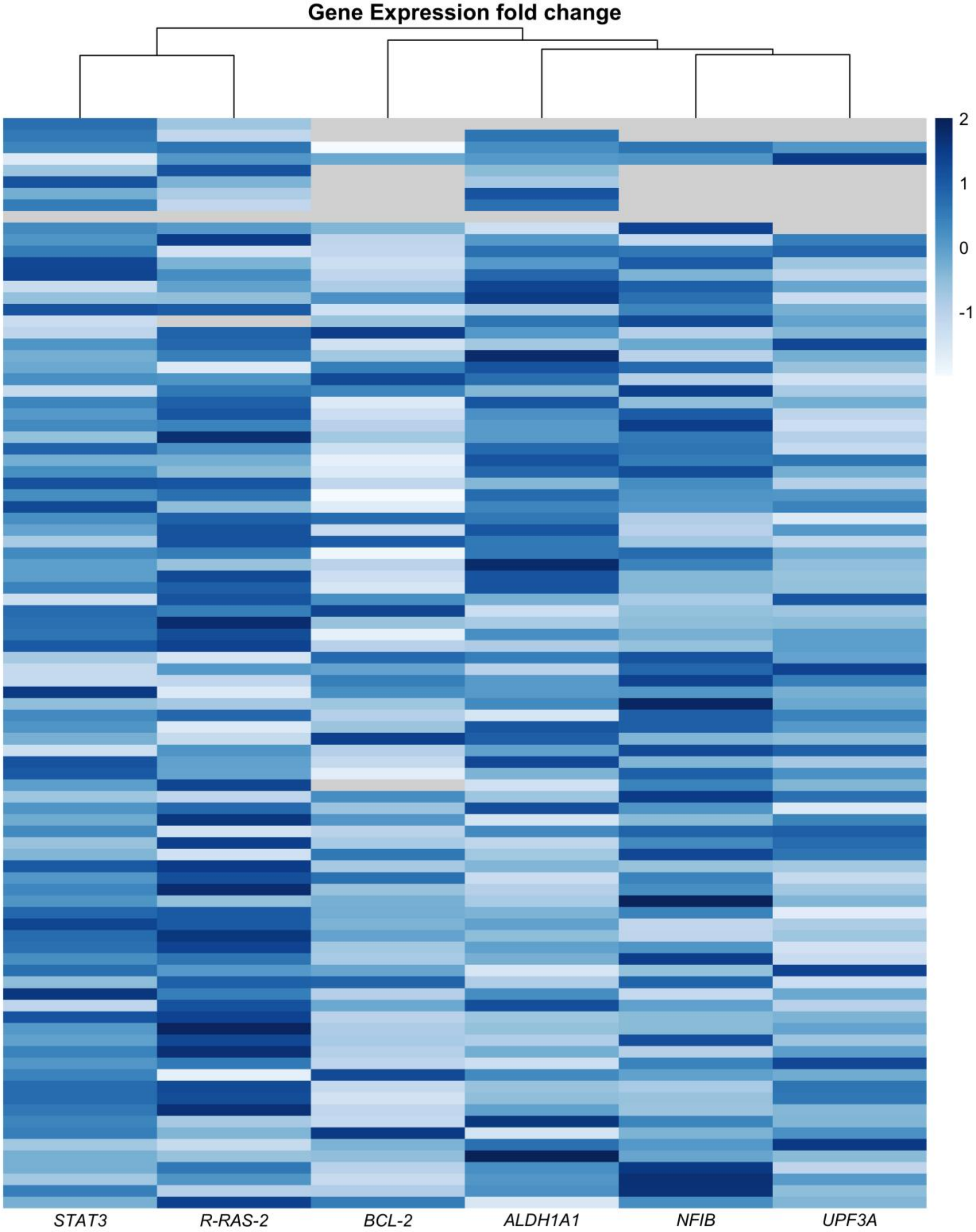


**Figure 1.** Heatmap of gene expression fold change after NAC treatment. Rows represent patients, columns represent genes (hierarchical clustering of columns); colour shows the $\log_2$ change in expression (After −Before) scaled within each patient. Grey cells indicate missing data
